# A regulated torsinA-CLCC1 interaction is critical for NPC biogenesis in neurons

**DOI:** 10.64898/2026.12.18.775001

**Authors:** Victor E. Cruz, Benjamin T. Harrington-Hall, Sourav Kolay, Thai-Thao Do, Sarah H. Shahmoradian, Samuel S. Pappas, William T. Dauer

## Abstract

Interphase nuclear pore complex (NPC) biogenesis requires nuclear membrane fusion, a process that remains poorly understood. In humans, a heterozygous torsinA-ΔE303 mutation causes DYT1 dystonia, while homozygosity for this loss-of-function allele in mice stalls NPC biogenesis and produces characteristic nuclear-envelope blebs. Here, using endogenous torsinA proximity labeling in developing mouse brain, we identify CLCC1 as a torsinA-associated protein, demonstrate direct binding, and show that loss of *Clcc1 in vivo* phenocopies the neuronal nuclear-envelope blebbing caused by torsinA deficiency. Cross-linking mass spectrometry, domain mapping and mutagenesis define a torsinA–CLCC1 interface distinct from reported computational predictions. Overexpression of the CLCC1 torsinA-binding domain disrupts NPC biogenesis, whereas mutations that impair binding largely abolish this effect, linking the experimentally defined interaction to NPC biogenesis. TorsinA forms distinct complexes with CLCC1 or torsinA cofactors LAP1/LULL1, and blocking cofactor engagement disrupts NPC biogenesis. Increasing CLCC1 expression rescues NPC biogenesis defects in torsinA-null neurons, placing CLCC1 functionally downstream of torsinA. Together, these findings support a model of regulated torsinA–CLCC1 engagement and cofactor-mediated complex remodeling during interphase NPC biogenesis.

## Introduction

Molecular exchange between the nucleus and cytoplasm occurs through the selectively permeable nuclear pore complex (NPC), a massive membrane-embedded channel that spans the nuclear envelope (NE) ^1^. The NE is composed of apposed bilayers, a nucleoplasmic-facing inner nuclear membrane (INM) and a cytoplasmic-facing outer nuclear membrane (ONM) that is continuous with the endoplasmic reticulum (ER) ^2^. During interphase NPC biogenesis, NPC proteins begin to assemble at the INM, which bends outward to form a bud that extends into the perinuclear space. As the bud grows toward the ONM, the two membranes eventually fuse to create the channel spanning the NE ^3^. This process is particularly important in neurons, which must insert and replace NPCs without disassembling their NE throughout their long lifetimes ^4, 5^. Yet the membrane-fusion event essential to this process remains poorly understood.

TorsinA is a membrane-anchored AAA+ protein that resides within the perinuclear space and continuous ER lumen ^6–8^. Heterozygous loss of torsinA function (*TOR1A^ΔE/+^*) causes the neurodevelopmental movement disorder DYT1 dystonia ^9, 10^. More severe loss of torsinA function in animal and cellular models (e.g., *Tor1a*^ΔE/ΔE^ or *Tor1a*^KO/KO^) disrupts interphase NPC biogenesis, causing unresolved intermediates that expand into the perinuclear space and form characteristic NE blebs ^10–15^. This phenotype is developmentally restricted, emerging during an early period when neurons have limited compensation from the later expressed torsinA paralog, torsinB ^16, 17^. In mouse brain, later endogenous torsinB expression resolves the overt membrane deformations, but persistent abnormalities, including NPC clustering, remain ^11, 12, 17^. Thus, torsinA is linked to a critical developmental step in interphase NPC biogenesis during neuronal maturation.

While torsinA is clearly required for interphase NPC biogenesis, its mechanistic role remains unclear. The accumulation of stalled intermediates and NE blebs in torsinA-deficient neurons points to a defect at or near the INM–ONM fusion step ^12, 18, 19^. Because torsinA lacks homology to conventional fusogenic proteins ^20–23^, we reasoned that it instead acts through or with a membrane-remodeling effector.

We therefore used endogenous torsinA proximity labeling in developing mouse brain during a period of highly active NPC biogenesis ^12^ to identify candidate proteins that might mediate this membrane remodeling step. This unbiased approach identified CLCC1, a conserved ER/NE membrane protein whose yeast homologs have been implicated in NPC biogenesis ^24–26^. Two recent studies independently identified CLCC1 as a torsin-associated protein and implicated it in NPC biogenesis and ER membrane homeostasis ^27, 28^. These findings establish an association between torsinA and CLCC1. The mechanistic basis of this association remains unresolved, including whether and where the two proteins bind directly, how binding is regulated, and how the interaction contributes to neuronal NPC biogenesis.

We find that torsinA directly binds CLCC1 and experimentally map a binding surface distinct from the computationally predicted interface. Loss of CLCC1 *in vivo* phenocopies the neuronal nuclear envelope blebbing caused by torsinA deficiency. Selective interference of the torsinA-CLCC1 interaction in cells, through overexpression of the torsinA binding domain, disrupts NPC biogenesis, supporting a functional requirement for their physical interaction. We further show that torsinA forms distinct complexes with either CLCC1 or its ATPase-activating cofactors LAP1 and LULL1, consistent with mutually exclusive binding states and supporting a model of regulated torsinA–CLCC1 engagement. Importantly, increasing CLCC1 levels bypasses the requirement for torsinA in torsinA-null neurons, placing CLCC1 functionally downstream of torsinA and supporting a model in which torsinA regulates CLCC1-dependent NPC biogenesis.

## Results

### Endogenous torsinA-APEX proximity labeling in developing brain identifies CLCC1 as a torsinA-associated protein

To identify torsinA-associated proteins during neuronal NPC biogenesis, we generated a knock-in mouse in which APEX2 is fused to the C-terminus of torsinA at its endogenous locus (Fig. 1A, Sup. Fig. 1A). The APEX2 tag did not detectably impair torsinA function, as *Tor1a^APEX/APEX^* mice were viable and appeared phenotypically normal, with no phenotypes associated with torsinA loss-of-function (Sup. Fig. 1B-C) ^10, 13, 29, 30^. Peroxide-dependent biotinylation confirmed robust APEX2 activity (Sup. Fig. 1D-E). We performed proximity labeling in acute brain slices from P4 mice, when neuronal NPC biogenesis is highly active ^12^. Mass spectrometry of affinity-purified biotinylated proteins identified 139 candidate torsinA-associated proteins, with torsinA itself among the most highly enriched ER-lumenal proteins (Fig. 1B, Sup. Table 1). Known torsinA interactors, torsinB, LULL1 and LAP1 were enriched in our analysis, supporting the validity of the approach ^31, 32^.

**Figure 1:**
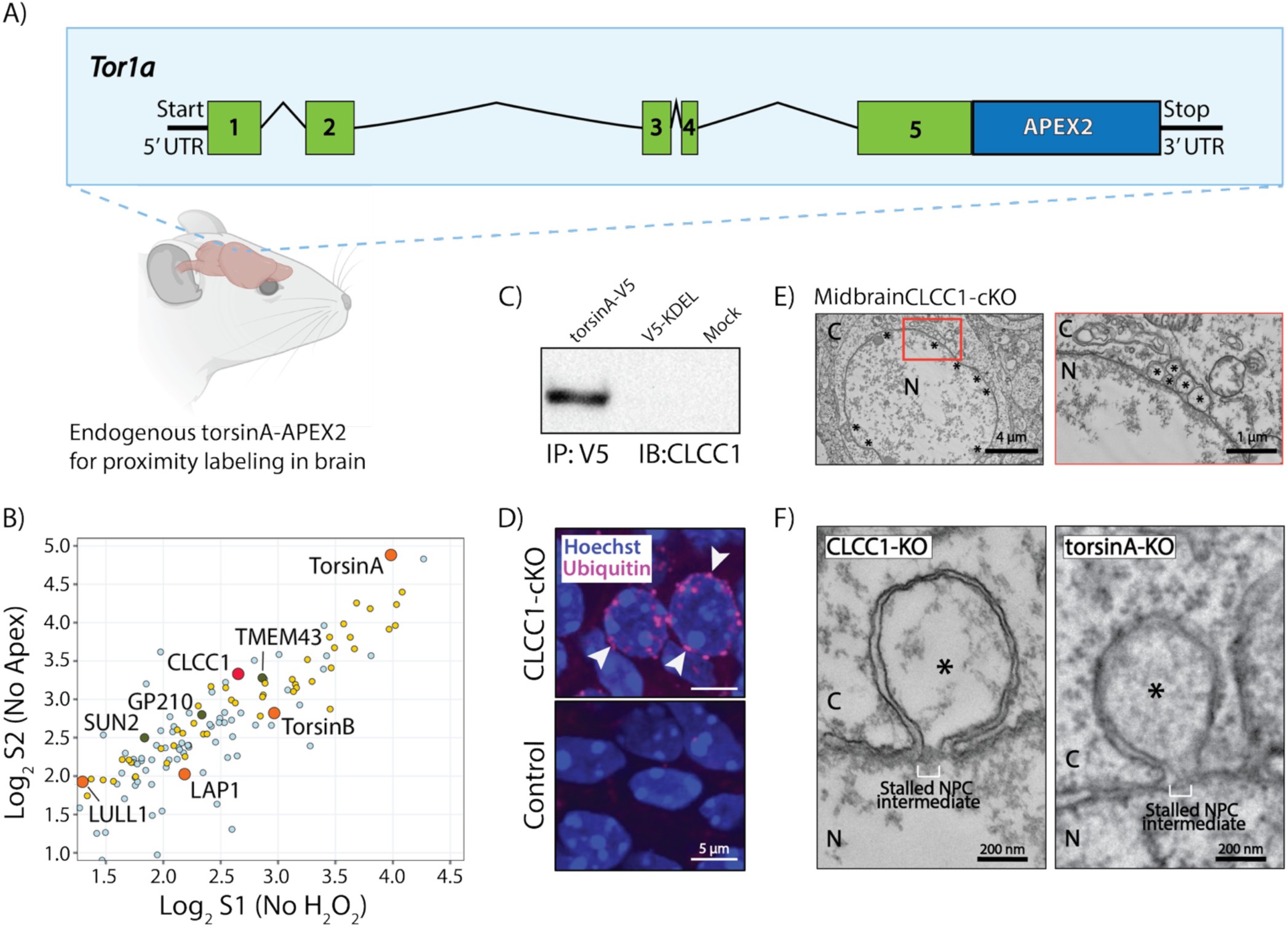
CLCC1 associates with torsinA in brain and is required for neuronal NPC biogenesis. **(A)** Diagram of *Tor1a gene* with *APEX2* fused to the 3’ end of the fifth exon. **(B)** Enrichment plot of candidate torsinA interactors identified by streptavidin pull-down and mass spectrometry. X and Y axes denote enrichment following normalization to a no H_2_O_2_ (Log S1) and no APEX2 (Log S2) controls, respectively. Known torsinA interactors are colored orange. Putative interactors identified in previous studies are colored forest green. Abundant ER chaperones, disulfide isomerases and glycosyl transferases are colored yellow. CLCC1 is colored red. All other ER proteins are colored as blue points. **(C)** Immunoblot of CLCC1 from torsinA-APEX2-V5, APEX2-V5-KDEL or mock pulldowns. **(D)** Confocal imaging of ubiquitin immunostained striatal tissue from CLCC1 conditional knockout (Dlx5/6-Cre) (cKO) or wild-type mice. Perinuclear ubiquitin puncta are denoted with white arrows. Scale bar = 5 µm. **(E)** Transmission electron microscopy images of nuclear envelopes. Left panel is derived from CLCC1-cKO mouse midbrain (scale bar = 4 µm). Right inset shows the boxed area at higher magnification (scale bar = 1 µm). N and C denote nucleus and cytoplasm respectively, asterisks denote blebs. **(F)** Comparison of NE blebs between CLCC1-cKO (left) and torsinA-KO neurons (right). Scale bar = 200 nm. *N* and *C* denote nucleus and cytoplasm, respectively. Asterisks denote blebs.

Among the candidates identified by our APEX screen, CLCC1 was particularly compelling because loss of CLCC1 causes NE blebs in liver ^33^, while loss of its yeast homologs Brr6 or Brl1 similarly produces blebs associated with defective NPC biogenesis ^25, 26^. CLCC1 is a three-pass ER membrane protein with two lumenal domains ^34, 35^, making it topologically accessible to torsinA. To validate the APEX2 finding, we performed V5-affinity pulldown in HEK cells overexpressing torsinA-APEX2-V5 fusion protein, which robustly co-immunoprecipitated endogenous CLCC1 relative to APEX2-V5-KDEL and bead-only controls (Fig. 1C). Whether CLCC1 has a corresponding role in neuronal NPC biogenesis, however, was unknown. We therefore generated and examined a neuronal-specific *Clcc1* conditional knockout mouse (CLCC1-cKO). The brains of these mice displayed prominent ubiquitin-positive puncta at the neuronal NE (Fig. 1D), a hallmark of NE blebs. Electron microscopy confirmed the presence of blebs morphologically indistinguishable from those observed in torsinA-deficient neurons (Fig. 1E-F) ^10–12, 15^. Together, the biochemical association and convergent neuronal phenotypes implicate CLCC1 in the torsinA-dependent pathway of neuronal NPC biogenesis.

### TorsinA directly binds the CLCC1 globular domain

Based on protein topology, any direct interaction between torsinA and CLCC1 should occur through one of CLCC1’s two ER-luminal domains (ERDI or ERDII). We therefore developed a binding assay in *E. coli*, co-expressing His-SUMO-tagged torsinA with MBP-tagged CLCC1-ERDI (Fig. 2A). Nickel-NTA purification without ATP supplementation recovered torsinA and CLCC1-ERDI at an apparent 1:1 stoichiometry, whereas His-SUMO alone did not appreciably copurify CLCC1-ERDI (Fig. 2B). Proteolytic removal of the solubility tags (Sup. Fig. 2A) and mass spectrometry confirmed the identities of the purified proteins. Thus, torsinA directly binds CLCC1 independent of ATP supplementation, forming a stable complex with an apparent 1:1 stoichiometry.

**Figure 2:**
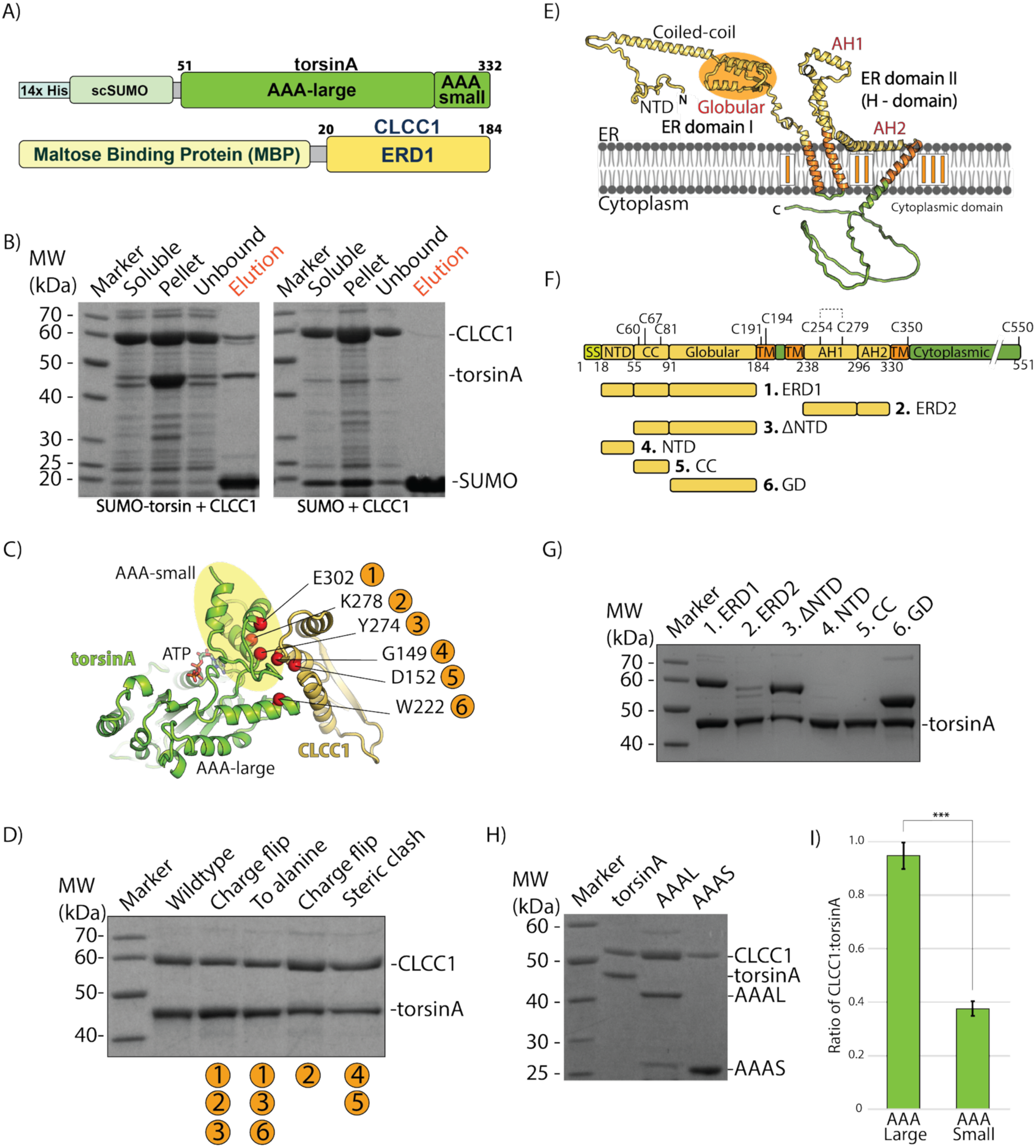
TorsinA directly binds CLCC1 through an interface distinct from structural predictions. **(A)** Schematic of tagged torsinA and CLCC1 constructs used for co-expression and purification from *E. coli* in panel (B) and related panels (D), (G) and (H). **(B)** SDS-PAGE of Nickel-NTA purification of 14xHis-SUMO or 14xHis-SUMO-torsinA (aa. 51-332) co-expressed with MBP-CLCC1 ERD1 (aa. 20-184) in *E. coli*. **(C)** AlphaFold3 prediction of the torsinA-CLCC1 complex. Key interface residues are numbered and shown as red spheres on the model. The torsinA AAA-small domain is highlighted with a yellow oval. **(D)** SDS-PAGE of torsinA CLCC1 co-purification using mutations designed to disrupt the AlphaFold3 predicted interface. Mutated residues are numbered as in (C). Mutational interrogation of the predicted torsinA–CLCC1 interface. Charge reversal – E302R, K278E, Y274E (torsinA); K278E alone (torsinA). Alanine substitutions – E302A, Y274A, W222A (torsinA). Steric clash – G149R, D152R (CLCC1). **(E)** AlphaFold3 prediction of full-length CLCC1 shown in a lipid bilayer. Domains and motifs labeled. The CLCC1 globular domain is highlighted with an orange oval. Transmembrane helices denoted by Roman numerals (I, II, III). **(F)** Schematic of CLCC1 with domains labeled as in (E). Internal disulfide bond indicated by dotted line. CLCC1 truncations used for domain mapping are labeled 1-6. **(G)** SDS-PAGE of copurification corresponding to torsinA-CLCC1 domain mapping. Constructs correspond to those shown in (F). **(H)** Representative purification of CLCC1-GD from co-expression with either torsinA containing both AAA-large and AAA-small domains (aa. 51-332), or the torsinA AAA-large (aa. 51-270) or AAA-small (aa. 271-332) domains in isolation. **(I)** Quantification of (H) showing the CLCC1-to-torsinA band intensity ratios for either, normalized to torsinA band intensity from three biological replicates. Welch’s t-test, p = 0.000289. Data are presented as mean ± SD.

To define the torsinA-CLCC1 binding interface, we first tested an AlphaFold3 (AF3) ^36^ structural prediction, which has been used in recent studies ^27, 28^. We introduced mutations designed to disrupt the predicted contact surfaces on either torsinA or CLCC1. Neither alanine substitutions, charge reversals, nor steric substitutions measurably disrupted binding (Fig. 2C–D), indicating that the experimentally observed interaction is not explained by the predicted interface. We therefore mapped the interaction independently using domain deletion approaches.

Domain mapping localized torsinA binding to the globular domain of CLCC1-ERDI (GD; aa 91–164), which was both necessary and sufficient for stable complex formation (Fig. 2E–G). The N-terminal and coiled-coil regions of ERDI were dispensable, while ERDII was recovered only weakly, likely mediated by non-specific interactions associated with hydrophobic residues within the ERDII amphipathic helix ^24–26, 33, 37^. Complementary domain mapping of torsinA showed that the AAA-large domain bound CLCC1 at apparent 1:1 stoichiometry, whereas the AAA-small domain exhibited weaker sub-stoichiometric binding (Fig. 2H-I) in a manner inconsistent with computational predictions.

Together, these experiments establish that the CLCC1 globular domain binds torsinA directly, with AAA-large domain mediating the predominant interaction. Although the contribution of the AAA-small domain remains unresolved, our experimental findings define a binding architecture distinct from that predicted by AF3.

### An experimentally defined torsinA–CLCC1 interface is required for NPC biogenesis

Because mutations targeting the AF3-predicted interface failed to disrupt torsinA-CLCC1 binding, we next sought to map the interface experimentally. We performed DSS cross-linking coupled to mass spectrometry on purified torsinA–CLCC1-GD complexes ^38^ (Fig. 3A). Five high-confidence intermolecular cross-links were reproducibly detected, all between the AAA-large domain of torsinA and the CLCC1 GD (Fig. 3B). The cross-linked residues clustered on the backside of the torsinA AAA-large domain (the surface opposite the ATP binding pocket; “backside loop”), broadly aligning with our domain mapping results (Fig. 3C).

**Figure 3:**
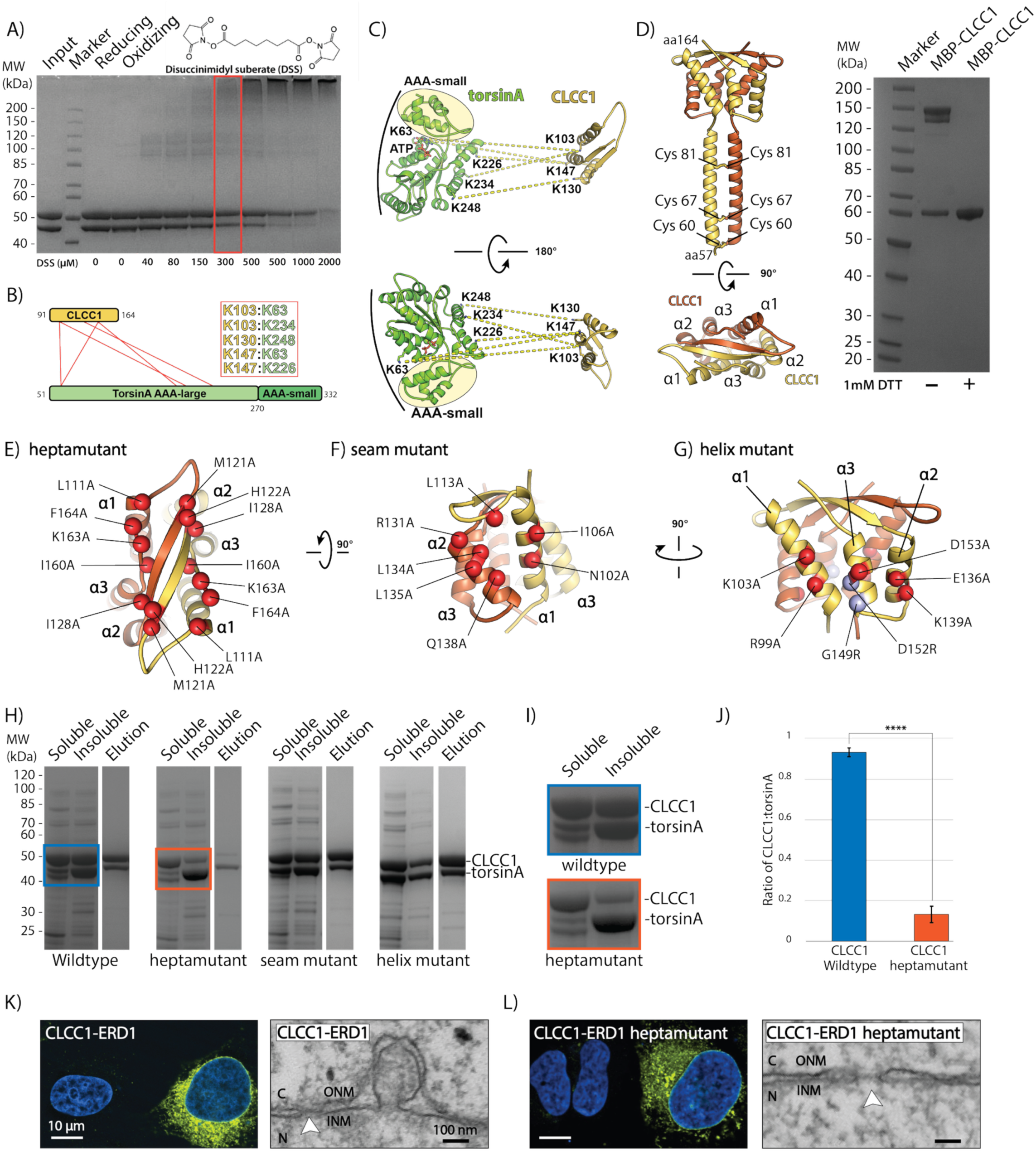
Disrupting the torsinA–CLCC1 interaction impairs NPC biogenesis. **(A)** SDS-PAGE of co-purified torsinA and CLCC1-GD cross-linked with a range of disuccinimidyl suberate (DSS) concentrations. Red box denotes the concentration used for mass spectrometry. **(B)** The top 5 cross-links from five technical replicates mapped onto torsinA and CLCC1 diagrams. **(C)** Three-dimensional representation of the top five crosslinks from (B). TorsinA AAA-small domain highlighted as in Fig 2C. **(D)** Left: AlphaFold3 prediction of CLCC1-ERD1 (aa. 57-164). Cysteines involved in disulfide bonds are shown as sticks and numbered. Right: SDS-PAGE of purified MBP-fused CLCC1-ERD1. Band size is consistent with CLCC1 dimers in the absence of DTT. **(E-G)** CLCC1 mutation sets tested in the torsinA-CLCC1 co-expression system depicted in (H). **(H)** SDS-PAGE of CLCC1 mutant sets indicated in (E-G). **(I)** Inset of soluble and insoluble lanes of wild-type torsinA co-expressed with either wild-type CLCC1 (blue) or the CLCC1 heptamutant (orange) from (H). **(J)** Quantification of CLCC1-to-torsinA band intensity ratios of either wild type CLCC1 or CLCC1 heptamutant from elution lanes in (H). CLCC1:torsinA band intensity ratios from the elution of three biological replicates as in (H). Wild-type and heptamutant colored as in (I). Welch’s t-test, p < 0.0001. Data are presented as mean ± SD. **(K-L)** Correlative light and electron microscopy of U2OS was used to identify cells overexpressing CLCC1-ERD1 (K) or CLCC1-ERD1 heptamutant (L). Nuclear membranes of GFP-positive transiently transfected cells were examined with transmission electron microscopy. NE blebs were frequently observed in cells expressing wild-type CLCC1-ERD1 but were rare in cells expressing the CLCC1-ERD1 heptamutant. *N* and *C* represent nucleus and cytoplasm, respectively. White arrowheads denote mature NPCs. Confocal microscopy scale bar = 10 µm. TEM micrograph scale bar = 100 nm.

We used these spatial constraints to map the CLCC1 side of the interface. CLCC1-ERDI forms a disulfide-stabilized dimer, with the GD comprising three helices and a β-strand (Fig. 3D). We systematically mutagenized solvent-exposed residues across the dimer seam, three-helix bundle, and β-strand region (Fig. 3E–G). Mutations along the dimer seam (Fig. 3F; “seam mutant”) or within the AF3-predicted three-helix interface (Fig. 3G; “helix mutant”) had little effect on torsinA binding. In contrast, substitutions clustered along and around the β-strand (Fig. 3E; “heptamutant”) markedly reduced CLCC1 copurification with torsinA (Fig. 3H–J). Size-exclusion chromatography further showed that wild-type CLCC1-GD behaved as a dimer, whereas the binding-defective heptamutant is predominantly monomeric (Sup. Fig. 2B).

Together, these findings identify the β-strand-containing region of the CLCC1 GD as critical for torsinA binding and show that mutations in this region also disrupt CLCC1 dimerization. Whether the reduced torsinA binding reflects disruption of direct contacts, loss of dimerization, or both remains unresolved.

We next tested whether a direct interaction between torsinA and CLCC1 is required for NPC biogenesis by overexpressing ER-targeted wild-type CLCC1-ERDI to outcompete endogenous torsinA-CLCC1 interactions and assessing bleb formation (Fig. 3K-L). Overexpression of wildtype CLCC1-ERD1 induced stalled NPC intermediates and NE blebs in U2OS cells (41.7 % of scored cells had blebs, n = 36). In contrast, blebs were rarely if ever observed in cells expressing the torsinA binding-defective CLCC1-ERDI heptamutant (2.4 % of scored cells had blebs, n = 41). The single cell with blebs in the heptamutant appeared to be degenerating and displayed additional vacuolar membrane abnormalities. Thus, overexpression of a CLCC1 domain that retains torsinA binding disrupts NPC biogenesis, whereas mutations that impair binding largely abolish this effect. These findings provide strong evidence that the torsinA-CLCC1 physical interaction is required for NPC biogenesis.

### TorsinA forms alternative CLCC1- and cofactor-bound complexes

The torsinA backside loop, implicated in the regulation of torsinA oligomerization, adopts different conformations in cofactor-bound and torsinA-bound structures (Fig. 4A–B) ^21, 22, 39^. Because several CLCC1 cross-links map near this region, we asked whether the backside loop itself is required for CLCC1 binding. TorsinA constructs containing backside-loop truncations retained CLCC1 binding (Fig. 4C), indicating that the loop is not essential for the interaction despite its proximity to the mapped binding surface. Because the backside loop undergoes conformational changes upon cofactor engagement ^39, 40^, we next explored the potential interplay between torsinA binding to CLCC1 and its engagement with the torsinA cofactors LAP1 and LULL1.

**Figure 4:**
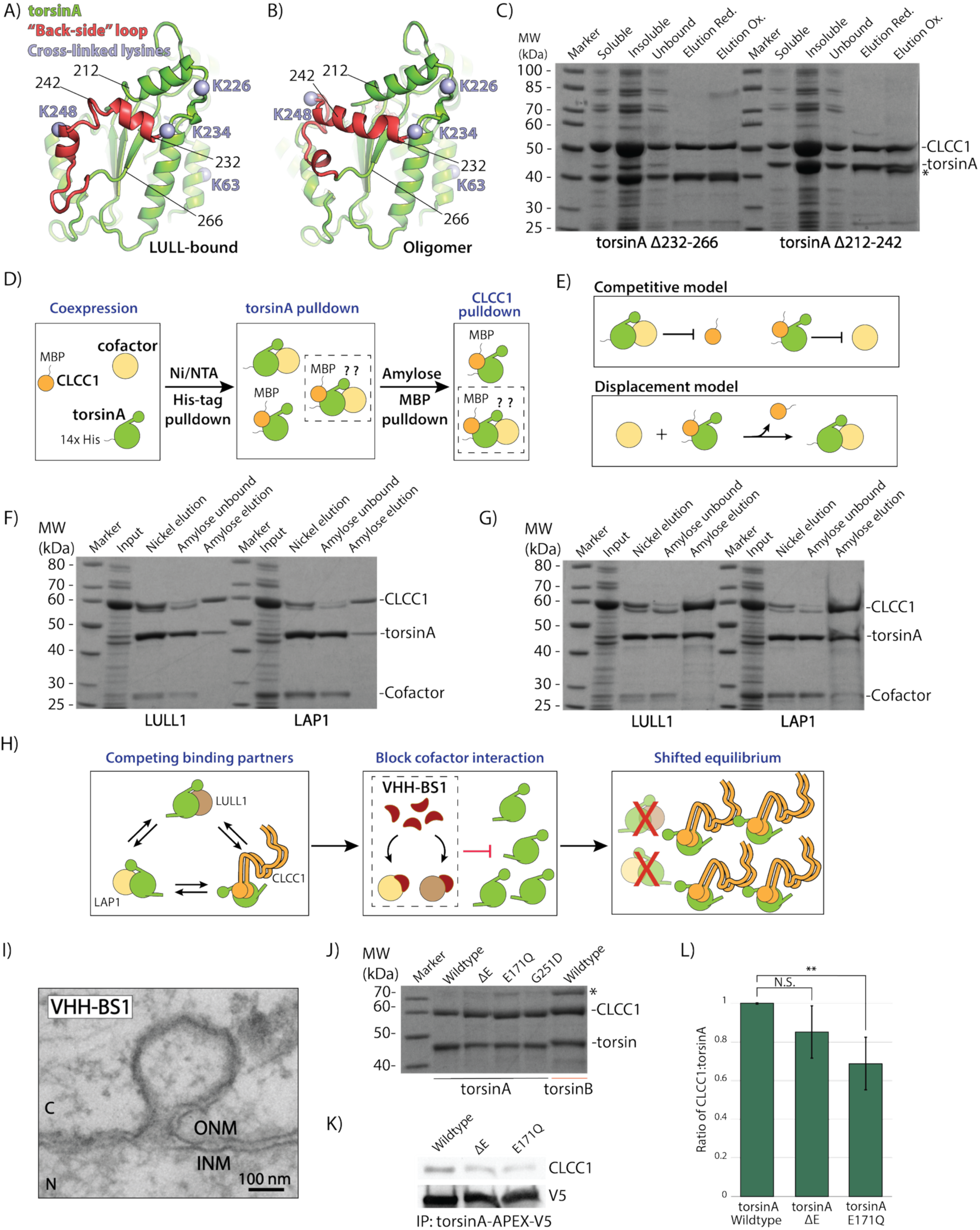
TorsinA engages CLCC1 and its cofactors in distinct, functionally important complexes. **(A-B)** TorsinA back-side loop (red) in LULL1-bound versus homo-oligomer conformations. Crosslinked residues from Fig 3A-C shown as blue spheres. Numbered residues denote truncation boundaries used in (C). **(C)** SDS-PAGE of torsinA truncations co-purifying with CLCC1. An oxidizing lane is included to assess protein folding. Folded torsinA forms an internal disulfide bond that results in a doublet in oxidizing conditions, denoted with an asterisk. **(D)** Scheme for the purifications of torsinA, CLCC1, and the torsinA coactivators LAP1 and LULL1. **(E)** Diagram of two opposing models for the regulation of torsinA-CLCC1 and torsinA coactivators. Top panel is a competitive model where binding of either CLCC1 or a torsinA cofactor prevents recruitment of the other. Bottom panel is a displacement model where a torsinA cofactor can displace CLCC1 from pre-formed torsinA-CLCC1 complexes. **(F-G)** SDS-PAGE gel of purifications described in (D) loaded with equal volumes of Nickel elution, Amylose Unbound and Amylose Elution (F) or with loading normalized to torsinA band intensity (G). **(H)** Logic of VHH-BS1 disruption of torsinA-CLCC1 and torsinA-coactivator equilibrium. Left panel – torsinA presumably partitioned into distinct protein complexes that exist in some equilibrium. Middle panel – VHH-BS1 blocks the torsinA binding site of both LAP1 and LULL1 increasing the free pool of torsinA. Right panel – Displacing torsinA from its cofactors LAP1 and LULL1 shifts torsinA equilibrium towards torsinA-CLCC1 complexes. **(I)** NE blebs evident in micrographs of U2OS cells overexpressing VHH-BS1 within the NE/ER. *N* and *C* denote nucleus and cytoplasm, respectively. Scale bar = 100 nm. **(J)** SDS-PAGE gel of CLCC1 co-purified with torsinA containing the dystonia related ΔE, ATP hydrolysis deficient E171Q, and oligomerization deficient G251D mutations or with torsinB. Asterisk denotes a contaminating protein from *E. coli.* **(K)** torsinA-APEX2-V5 immunoprecipitation from HEK293 cells expressing wild-type torsinA, torsinA-E171Q, or torsinA-ΔE. Immunoblot for CLCC1 (top row) and V5 (bottom row). **(L)** Quantification of CLCC1-to-torsinA band intensity ratios from (K). ANOVA with Dunnett’s Multiple Comparison. WT vs. ΔE p = 0.1575 (n = 4 biological replicates); WT vs. E171Q p = 0.0059 (n = 4 biological replicates). Data are presented as mean ± SD.

To determine whether torsinA can simultaneously engage CLCC1 and either cofactor, we co-expressed catalytically deficient torsinA E171Q, which stably binds LAP1 or LULL1 in the presence of ATP ^23, 31, 40, 41^, with MBP-CLCC1-ERDI and the lumenal domain of either LAP1 or LULL1 (Fig. 4D-E). As expected, following torsinA purification, all three proteins were present. However, subsequent affinity purification of CLCC1 recovered torsinA while LULL1 was absent and LAP1 was almost completely depleted (Fig. 4F-G). Thus, under these conditions, torsinA preferentially forms either CLCC1- or LAP1/LULL1-containing complexes rather than a stable ternary complex, consistent with alternative torsinA-bound states. These findings raise the possibility that cofactor-induced conformational changes regulate CLCC1 binding.

The identification of alternative CLCC1- and cofactor-bound states raised the question of whether LAP1/LULL1 engagement is required for normal NPC biogenesis. To test this possibility, we blocked torsinA engagement with these cofactors using VHH-BS1. VHH-BS1 binds the lumenal domain of LAP1 near its arginine finger, preventing torsinA engagement ^20^ (Fig. 4H). Because the corresponding region is conserved in LULL1 ^20, 21, 31^ (Sup. Fig. 3A-F), we tested VHH-BS1 against both cofactors and found stable binding to human and mouse LAP1 and LULL1 (Sup. Fig. 3G-N). ER-targeted expression of VHH-BS1 induced NE blebs (31 % of scored cells had blebs, n = 29) (Fig. 4I). Together, these findings demonstrate that LAP1/LULL1 engagement by torsinA is required for normal NPC biogenesis and, considered alongside the biochemical evidence for alternative torsinA-bound states (Fig. 4F-G), support a model in which these cofactors regulate the torsinA–CLCC1 interaction.

Given this apparent cofactor regulation of torsinA-bound states, we next examined whether mutations that affect its ATPase cycle or oligomerization alter CLCC1 binding. In the purified co-expression system, CLCC1 copurified with wild-type torsinA, disease-associated ΔE-torsinA, ATP-hydrolysis-deficient E171Q torsinA ^31^, and oligomerization-impaired G251D-torsinA ^39^ (Fig. 4J), indicating that none of these substitutions abolishes the intrinsic ability of torsinA to bind CLCC1. We further show that torsinB also co-purifies stoichiometric amounts of CLCC1, similar to torsinA, consistent with torsinB overexpression restoring normal NPC biogenesis during neuronal development in torsinA-cKO neurons ^12^. In cells, however, V5-affinity pulldown of E171Q-torsinA recovered substantially less CLCC1 than pulldown of either wild-type or ΔE-torsinA (Fig. 4K-L). Thus, although E171Q and ΔE-torsinA retain intrinsic CLCC1-binding capacity, E171Q association with CLCC1 is reduced in the cellular environment, consistent with partitioning of torsinA between alternative CLCC1- and cofactor-bound states ^6, 7, 40^.

### Functional CLCC1 bypasses the requirement for torsinA in neuronal NPC biogenesis

Having established the importance of torsinA–CLCC1 binding and its regulation by LAP1/LULL1, we next examined the functional contribution of CLCC1 to neuronal NPC biogenesis. We compared the overexpression of wild-type CLCC1-GFP with a CLCC1 mutant targeting the second amphipathic helix of the h-domain (CLCC1-AH2; L312D/I323D). Analogous mutations of a CLCC1 structural homolog, Brl1, arrest NPC-associated membrane remodeling in yeast ^24, 25, 33^.

In wild-type primary cortical neurons, wild-type CLCC1-GFP showed the expected ER/NE distribution ^34, 35, 42^ (Fig. 5A), whereas CLCC1-AH2-GFP accumulated in puncta at the NE, some of which colocalized with ubiquitin-positive structures (Fig. 5B) ^11, 14, 18^. Electron microscopy confirmed that CLCC1-AH2 expression produced NE blebs (Fig.5D) with the characteristic morphology of stalled NPC intermediates in U2OS cells whereas wild-type CLCC1 did not (Fig. 5C) ^3, 12^. Thus, perturbing the CLCC1 h-domain disrupts neuronal NPC biogenesis, supporting a role for CLCC1 in the membrane-remodeling step ^24, 33^.

**Figure 5:**
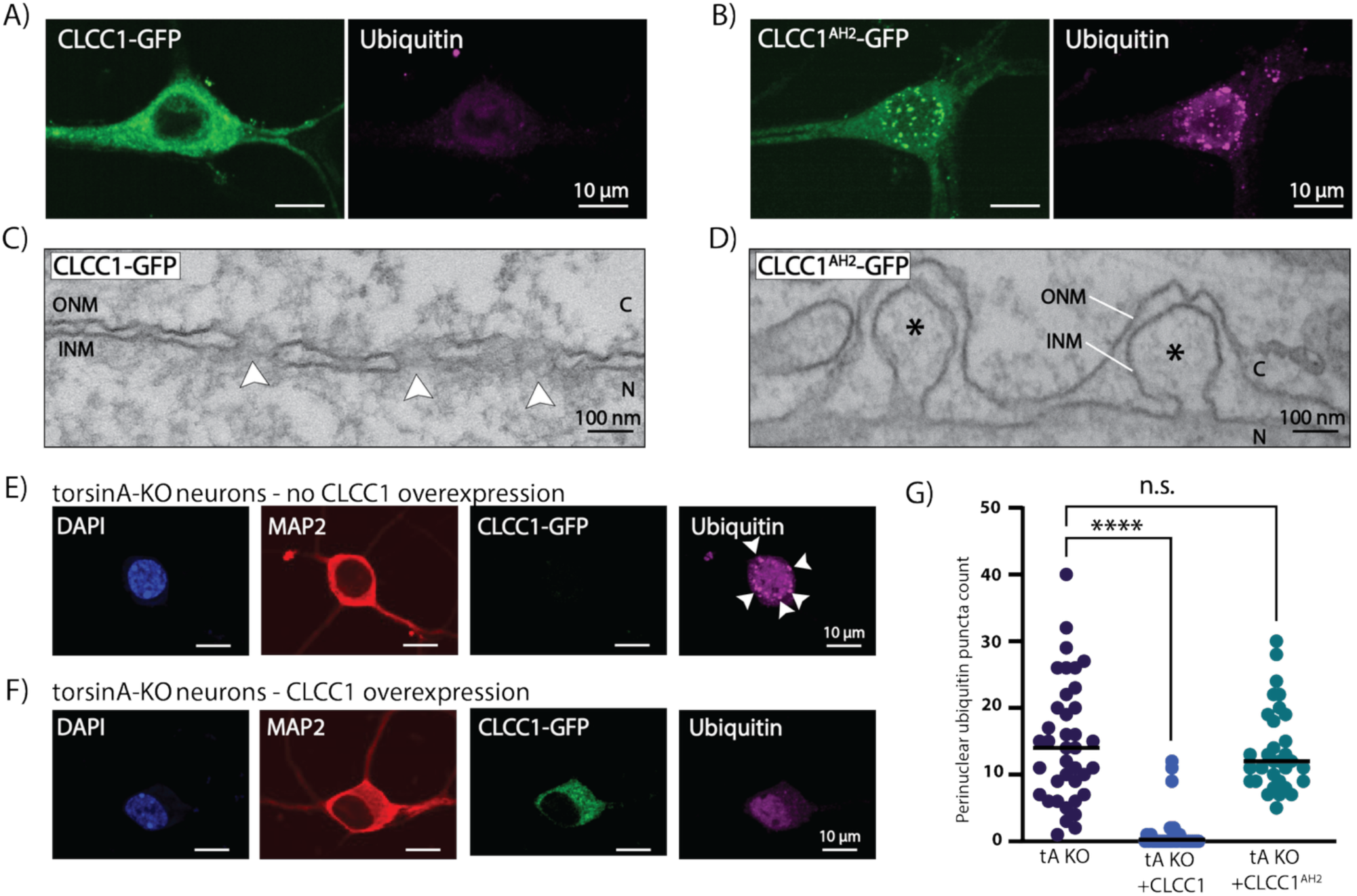
CLCC1 overexpression bypasses the requirement for torsinA in neuronal NPC biogenesis. **(A)** Confocal maximum intensity projection images of GFP and ubiquitin immunostaining following overexpression of wild-type CLCC1-GFP in mouse primary neurons. Scale bar = 10 µm. **(B)** Confocal maximum intensity projection images of GFP and ubiquitin immunostaining following overexpression of CLCC1^AH2^-GFP in primary neurons, with perinuclear ubiquitin puncta. Scale bar = 10 µm. **(C)** Transmission electron microscopy showing the nuclear envelope of U2OS overexpressing CLCC1-GFP. White arrowheads denote mature NPCs. Scale bar = 100 nm. **(D)** Transmission electron microscopy showing nuclear envelope of U2OS overexpressing CLCC1^AH2^-GFP. Asterisks denote blebs. Scale bar = 100 nm. **(E)** Confocal maximum intensity projection images of torsinA knockout primary neurons immunostained for MAP2 and ubiquitin. White arrows denote perinuclear ubiquitin puncta. **(F)** Confocal maximum intensity projection images of torsinA knockout neurons overexpressing CLCC1-GFP and immunostained for MAP2 and ubiquitin. No perinuclear ubiquitin puncta observed. Scale bar = 10 µm. **(G)** Quantification of perinuclear ubiquitin puncta in torsinA knockout primary neurons (E) and expressing either CLCC1-GFP (F) or CLCC1^AH2^-GFP (not shown) across two technical replicates. ANOVA with Dunnett’s Multiple Comparison torsinA KO vs. TorsinA KO + CLCC1 p < 0.0001(n = 38 for replicate 1, n = 35 for replicate 2). torsinA KO vs. TorsinA KO + CLCC1^AH2^ p = 0.7236 (n = 38 for replicate 1, n = 32 for replicate 2). Data are presented as mean ± SD.

To further define the functional relationship between torsinA and CLCC1, we asked whether increasing CLCC1 expression could bypass the requirement for torsinA during neuronal NPC biogenesis. Overexpression of wild-type CLCC1-GFP beginning at 4 days in vitro (DIV4) markedly reduced perinuclear ubiquitin-positive puncta in torsinA-null neurons (Fig. 5E–G). In contrast, expression of CLCC1-AH2-GFP failed to rescue this phenotype. CLCC1-AH2 retains the minimal torsinA binding domain, yet disrupts NPC biogenesis in wild-type neurons, indicating that physical association alone is insufficient for productive NPC biogenesis. Importantly, the ability of overexpressed, wild-type CLCC1 to promote NPC biogenesis in the complete absence of torsinA places CLCC1 functionally downstream of torsinA, supporting a model in which torsinA regulates a CLCC1-dependent process required for neuronal NPC biogenesis.

## Discussion

Using endogenous torsinA proximity labeling in developing mouse brain, we identify CLCC1 as a direct torsinA-binding partner and establish the functional importance of this interaction for neuronal NPC biogenesis. We experimentally define the torsinA–CLCC1 binding interface, revealing an architecture distinct from current structural predictions, and demonstrate that perturbing this interaction disrupts NPC biogenesis. We further establish that torsinA forms alternative complexes with CLCC1 or its cofactors LAP1 and LULL1, identifying a potential mechanism for regulating CLCC1 engagement. Finally, we extend previous findings that CLCC1 overexpression can bypass torsinA deficiency in developing neurons, the only cells known to exhibit stalled NPC biogenesis and characteristic nuclear-envelope blebs after loss of torsinA function. Together, these findings support a model in which torsinA facilitates CLCC1 function at nascent NPCs through direct binding, potentially by increasing its local concentration, with LAP1 and LULL1 promoting turnover of the torsinA–CLCC1 complex to enable subsequent rounds of NPC biogenesis (Fig. 6).

**Figure 6:**
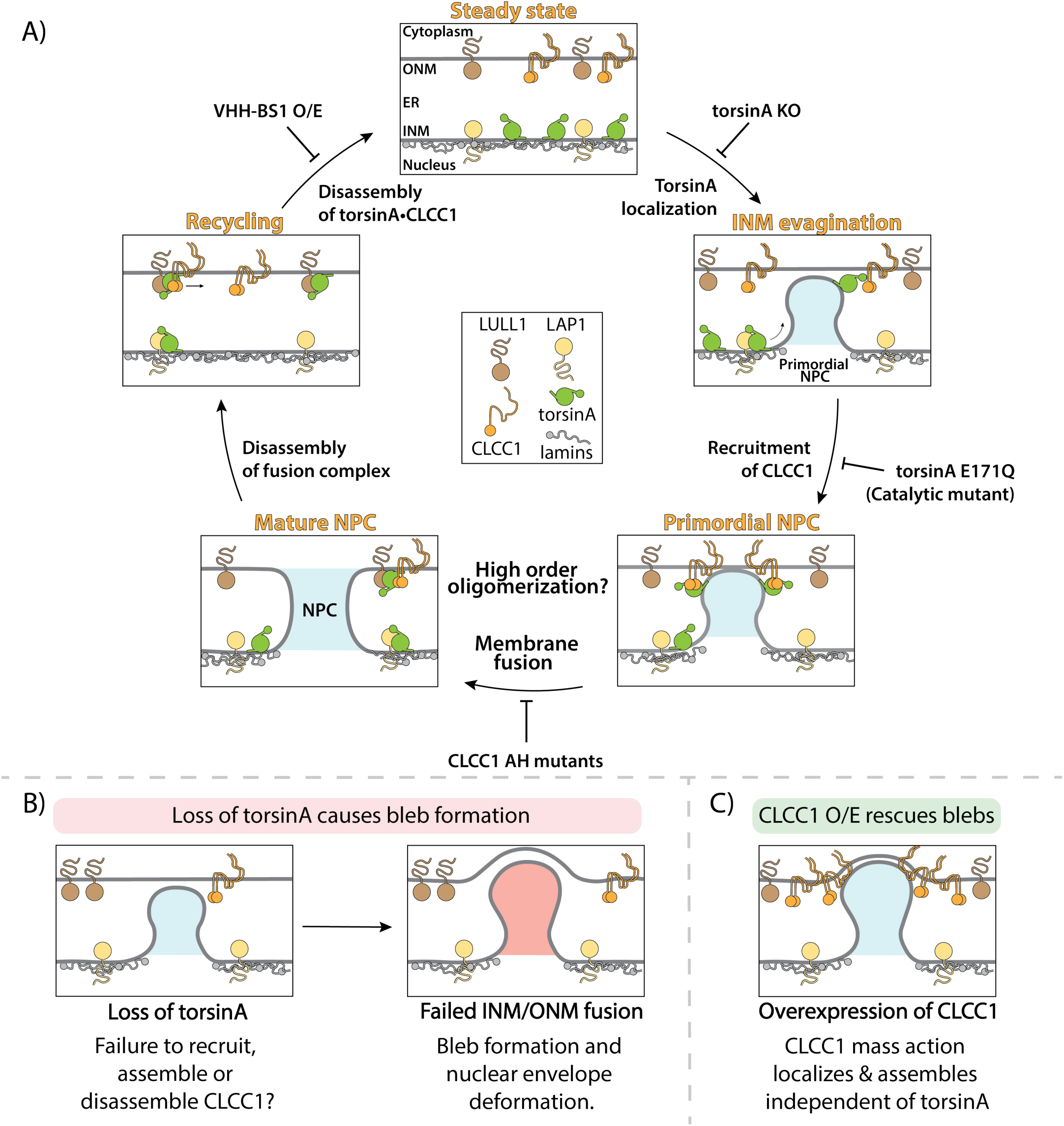
A model for regulated torsinA–CLCC1 function during NPC biogenesis. **(A)** Proposed cycle of torsinA-CLCC1 complex regulation during NPC biogenesis. **(B)** Proposed mechanism of loss-of-torsinA causing blebs. **(C)** Proposed mechanism of NPC biogenesis rescue by CLCC1 in torsinA knock-out neurons.

### An experimentally defined torsinA-CLCC1 interaction is functionally important for NPC biogenesis

Our experimental mapping of the torsinA-CLCC1 interaction provides important constraints on the organization and function of this complex. Recent studies identified a relationship between torsins and CLCC1 and used AlphaFold3 (AF3) structural predictions to interpret their interaction and propose models of complex assembly ^27, 28^. Our findings challenge this proposed architecture. Mutations targeting the AF3-predicted contact surfaces on either torsinA or CLCC1 did not measurably disrupt binding.

Instead, domain mapping and cross-linking mass spectrometry identify the CLCC1 globular domain and torsinA AAA-large domain as principal determinants of their interaction. Systematic mutagenesis further identifies a β-strand-containing region of CLCC1 as critical for torsinA binding, whereas mutations targeting the predicted three-helix interface have little effect. Thus, multiple independent experimental approaches define a mode of binding not adequately explained by the AF3 prediction. These results highlight the need for structural studies of the torsinA-CLCC1 complex, especially because mechanistic models of torsinA-CLCC1 INM-ONM fusion rely heavily on AF3 predictions ^24, 27, 28^.

Importantly, our findings also establish a functional relationship between torsinA-CLCC1 binding and NPC biogenesis. Overexpression of the isolated CLCC1-ERDI domain disrupts NPC biogenesis by competing with endogenous full-length CLCC1 for torsinA binding, whereas a heptamutant targeting the experimentally identified binding region, which markedly impairs torsinA association, fails to produce this effect. Thus, mutations in the experimentally defined CLCC1 binding region impair both torsinA association and the ability of isolated CLCC1-ERDI to disrupt NPC biogenesis. These findings directly link our experimental mapping of the torsinA–CLCC1 interaction to its functional importance during NPC biogenesis.

Our findings also raise questions about models in which torsinA promotes the assembly of large CLCC1 oligomeric structures. The confidence of the published oligomeric predictions is modest ^27, 28^, and our experimentally defined binding architecture differs from that used to support these models. Moreover, the formation of higher-molecular-weight torsinA–CLCC1 complexes does not necessarily establish that torsinA promotes CLCC1 oligomerization ^28^. Nevertheless, our findings do not establish the complete structure or stoichiometry of the complex or exclude higher-order assembly. In particular, the CLCC1 heptamutant impairs both dimerization and torsinA binding, leaving unresolved whether the binding defect reflects disruption of direct contacts, altered CLCC1 oligomerization, or both. Similarly, the weaker association observed with the isolated torsinA AAA-small domain may reflect additional contacts not captured by our current mapping. Defining the structure of the intact complex will be important for determining how torsinA engages CLCC1.

### Regulation of torsinA-CLCC1 engagement by torsinA cofactors LAP1 and LULL1

The relationship between CLCC1 and the established torsinA cofactors LAP1 and LULL1 provides an additional mechanistic constraint. Our biochemical experiments indicate that torsinA preferentially forms either CLCC1- or LAP1/LULL1-containing complexes rather than stable ternary assemblies. This observation suggests that cofactor engagement may regulate torsinA-CLCC1 complexes. Previous biochemical studies demonstrating LAP1-mediated disassembly of higher-order torsinA assemblies provide a precedent for such regulation ^39^. The conformational changes associated with cofactor binding, particularly those involving the torsinA backside loop, provide one potential mechanism. Although backside-loop truncations do not abolish CLCC1 binding, cofactor-dependent changes in its conformation could influence the accessibility or organization of the CLCC1-binding surface. The precise mechanism through which LAP1/LULL1 and CLCC1 compete for torsinA, however, remains to be determined.

The functional importance of cofactor engagement is underscored by our finding that VHH-BS1, which blocks torsinA binding to LAP1/LULL1, induces NE blebs. Under these conditions, torsinA is expected to retain the ability to bind CLCC1 but be unable to engage LAP1 or LULL1. Thus, although blocking cofactor engagement might favor the persistence of torsinA–CLCC1 complexes, these complexes may become nonproductive if their turnover is required for continued NPC biogenesis. Alternatively, VHH-BS1 could disrupt LAP1/LULL1-mediated torsinA localization within the NE ^43, 44^. These possibilities are not mutually exclusive. Together with the biochemical evidence for alternative torsinA-bound states, these findings suggest that productive torsinA function may require more than simply establishing a stable interaction with CLCC1. Cofactor engagement may promote an ATPase-dependent reset step, allowing torsinA and CLCC1 to participate in additional rounds of NPC biogenesis. This model is consistent with the established role of LAP1/LULL1 as torsinA ATPase activators ^23, 31, 40^, although whether LAP1/LULL1 directly promote remodeling or turnover of torsinA-CLCC1 complexes remains to be established.

### CLCC1-dependent NPC biogenesis in developing neurons

Previous studies established that increased CLCC1 expression can suppress NPC biogenesis defects associated with torsin deficiency in *Drosophila* and a HeLa model systems ^27^. Our findings extend this functional relationship to developing primary neurons, a particularly important context given the selective vulnerability of developing neurons to torsinA loss of function *in vivo*. The ability of neuronal CLCC1 deficiency to phenocopy the NE blebbing caused by torsinA loss further underscores the functional relationship between these proteins. Overexpression of wild-type CLCC1 promotes NPC biogenesis in torsinA-null neurons, demonstrating that increased CLCC1 can compensate for the absence of torsinA during this process. These findings reinforce a model in which CLCC1 functions downstream of torsinA and can support NPC biogenesis even in its absence through mass action.

The CLCC1-AH2 mutant provides additional mechanistic insight. Unlike wild-type CLCC1, CLCC1-AH2 fails to rescue torsinA-null neurons and itself disrupts NPC biogenesis in wild-type neurons and U2OS cells. Because this mutant is expected to retain torsinA binding, these observations indicate that physical association alone is insufficient for productive NPC biogenesis.

The importance of the AH2 region is consistent with studies of the yeast CLCC1-related protein Brl1, in which disruption of an amphipathic helix arrests NPC biogenesis ^25, 37^. Yeast Brl1 and Brr6 form a NE spanning complex, implicated in the late stages of NPC biogenesis ^25, 26, 45, 46^, although mammalian CLCC1 has subtly distinct architecture and may not recapitulate this arrangement ^24, 33^. Together with our ERDI mutagenesis experiments, these findings indicate that torsinA–CLCC1 binding is important for NPC biogenesis but is not, by itself, sufficient for productive NPC assembly. The AH2 region contributes to an additional CLCC1 function required for this process, although its precise molecular role remains unknown.

### A model for regulated torsinA–CLCC1 function during NPC biogenesis

Our findings support a model in which torsinA promotes NPC biogenesis through a direct interaction with CLCC1, with the cofactors LAP1 and LULL1 potentially promoting turnover of the torsinA-CLCC1 complex (Fig. 6A). At nascent NPCs, INM-localized torsinA may engage ONM-localized CLCC1, positioning it at the forming membrane bud and increasing its local concentration, potentially facilitating CLCC1 assembly ^27, 28^.

Upon INM-ONM fusion, torsinA-CLCC1 complexes would reside within a continuous membrane, potentially permitting engagement of torsinA by LAP1 or LULL1. Cofactor engagement could promote ATP-dependent remodeling or disassembly of the torsinA–CLCC1 complex, enabling its components to participate in additional rounds of NPC biogenesis (Fig. 6A). In this way, the changing membrane topology during NPC biogenesis may couple membrane fusion to disassembly and recycling of the torsinA–CLCC1 complex.

In the setting of torsinA loss-of-function, failure to position or concentrate CLCC1 at the forming membrane bud could impair membrane fusion, leading to the accumulation of stalled NPC intermediates as nuclear envelope blebs (Fig. 6B). The disease-associated torsinA ΔE mutant may disrupt this cycle at multiple steps. Its altered subcellular localization ^6, 7^ could impair productive engagement with CLCC1, while its reduced interaction with LAP1 and LULL1 could impair complex disassembly and recycling ^40, 41, 43^.

The ability of CLCC1 overexpression to bypass torsinA deficiency is consistent with this model. At physiological CLCC1 levels, its local availability at the forming membrane bud may be limiting, with torsinA facilitating its concentration at sites of NPC biogenesis. Supraphysiological CLCC1 expression may overcome this constraint, favoring productive engagement and potentially oligomerization independently of torsinA (Fig. 6C). This concentration-dependent bypass supports a role for torsinA as a regulator of NPC biogenesis, consistent with earlier findings ^11, 12, 14, 23^.

Our studies experimentally define a functionally important torsinA–CLCC1 interaction and suggest a model in which LAP1 and LULL1 promote dissociation or remodeling of the complex, potentially enabling repeated cycles of productive CLCC1 engagement. By establishing the binding architecture, linking this interaction to NPC biogenesis, and extending CLCC1-mediated rescue to developing neurons, these findings advance a molecular framework for understanding torsinA function in a process disrupted by the DYT1 dystonia mutation.

## Methods

### Animal generation and maintenance

Animal work described in this manuscript has been approved and conducted under the oversight of the UT Southwestern Institutional Animal Care and Use Committee.

The torsinA-APEX2 knock-in mouse line was generated on a C57Bl/6J background at the UT Southwestern Medical Center Transgenic Technology core using CRISPR genome editing ^47^. The reagents used for this method included Cas9 nuclease, Alt-R CRISPR-Cas9 crRNA, and a 952 bp ssDNA template procured from IDT. The guide RNA (gRNA) was selected using the CRISPOR design tool ^48^. The Alt-R gRNA sequence used was 5’-GACTACTACCTGGATGACTG-3’. The ssDNA template was designed to insert the APEX2 coding sequence at the 3’ end of the *Tor1a* coding region. The Alt-R gRNA was incubated with Cas9 protein to form a ribonucleoprotein complex (RNP) with a concentration ratio of 25:3:10 ng/ul for Cas9 protein, gRNA, and ssDNA, respectively. The CRISPR RNP complex and ssDNA donor template were microinjected into the pronucleus of fertilized one-cell eggs isolated from superovulated females. The eggs were incubated in media containing cytochalasin-B before and during microinjection to improve survival. The surviving eggs were transferred to the oviducts of day 0.5 pseudo-pregnant ICR females (Envigo, Inc.) to produce putative founder mice. Candidate founders were screened using PCR and sequencing, and a single sequence-validated knock-in line was expanded.

CLCC1-cKO mice were generated by breeding hemizygous Dlx5/6-Cre mice^49^ (Tg(dlx5a-cre)1Mekk/J; obtained from Jackson Laboratory; Stock #008199) with Clcc1-Flox mice^35^ with loxP sites flanking exons 6-8 (C57BL/6JCya-Clcc1em1flox/Cya; obtained from Cyagen; Product ID S-CKO-07287).

Mice were genotyped for Tor1a-APEX2, Clcc1, and Cre recombinase using PCR with the following primers:

Tor1a-APEX F1 (WT): TATGAAGTAGATGAGGACAT

Tor1a-APEX F2 (APEX): TATCGTTGCTCTATCTGG

Tor1a-APEX R (shared): GTAAAACTTACTTGTTCTGCC

Clcc1 F: GGCAGTGTGTTCCGTCTTATTTAT

Clcc1 R: GAAGCATGAGAAATGGTGCAGAC

Cre F (IMR1084): GCGGTCTGGCAGTAAAAACTATC

Cre R (IMR1085): GTGAAACAGCATTGCTGTCACTT

Band sizes (bp):Tor1a WT = 396; Tor1a-Apex2 = 553; Clcc1 WT = 218 ; Clcc1-Flox = 272; Cre^+^ = 100

### APEX2 biotinylation and tissue lysis

TorsinA-APEX2 knock-in mouse brains were collected and placed directly into ice-cold carbogenated (95 % O_2_/5 % CO_2_) artificial cerebrospinal fluid (ACSF, Tocris bioscience). 150 um brain slabs were generated on Leica VT1200S vibratome and incubated in carbogenated ACSF with 500 μM biotin phenol at 34 °C for 1 hour. 1 mM H_2_O_2_ was added to the media for 3 min with gentle swirling to ensure diffusion of H_2_O_2_ and then the reaction was quenched with ACSF containing 10 mM sodium ascorbate, 10 mM NaN_3_ and 5 mM Trolox. The brain slabs were washed 4 times with the quencher solution (5 min each) and processed for proteomics.

Enrichment and processing of biotinylated proteins was conducted as previously described ^50, 51^ with minor modifications. Immediately after the biotinylation reaction, tissues were flash frozen in liquid nitrogen and stored at −80 °C. Frozen tissue pellets were homogenized on ice in a glass dounce homogenizer in ice-cold RIPA lysis buffer, consisting of 50 mM Tris, pH 8.0, 150 mM NaCl, 1 % Triton X-100, .6 % SDS, 0.5 % sodium deoxycholate, 5 mM Trolox, 10 mM sodium ascorbate, 10 mM sodium azide, and 1× EDTA-free protease inhibitors (Roche). SDS-free RIPA buffer was added to each sample to yield 0.15 % SDS. The samples were incubated for 1hr at 4 °C for complete lysis followed by centrifugation at 14000 × g for 15min at 4 °C. Supernatants were transferred to a new pre-chilled Eppendorf tube.

### Capture of biotinylated proteins

Streptavidin magnetic beads (Pierce) were used to enrich biotinylated proteins from the brain lysates. Approximately 1mg protein was used for each proteomic sample. Streptavidin beads were washed twice with RIPA buffer and then incubated with lysates on a 4 °C rotator overnight.

Beads were then sequentially washed twice with 1 mL RIPA buffer, followed by washes with buffer supplemented with the following components: one wash with 1 mL 1 M KCl, once with 1 mL 0.1 M Na_2_CO_3_, once with 1 mL 2 M urea in 10 mM Tris-HCl pH 8.0. Two final washes were performed using 1 mL of RIPA buffer. On-bead trypsin digestion was performed after enrichment as described below.

### On bead digestion and LC-MS/MS

Following disulfide bond reduction and alkylation with tris(2-carboxyethyl)phosphine (TCEP, Sigma–Aldrich, 646547-10 x 1ML) and iodoacetamide (IAA, Sigma-Aldrich, I1149-5G), proteins on-beads were digested overnight with 1 µg trypsin (Thermo, 90059) in 80 µL of Tris buffer. The peptide eluates from the S-Traps were cleaned using a Waters HLB microelution plate and were then dried and reconstituted in TEAB buffer.

The TMT 10plex Isobaric Mass Tagging Kit (Thermo) was used to label the samples as per the manufacturer’s instructions (TMT-131 reagent not used), quenched with 5 % hydroxylamine, and the samples were combined. Samples were cleaned again using a Waters HLB microelution plate and were then dried and reconstituted in 20 µL of a 2 % acetonitrile, 0.1 % TFA buffer, such that ∼1.5 µg of peptides were injected for the LC-MS/MS analysis.

Peptide samples were analyzed on a Thermo Orbitrap Eclipse MS system coupled to an Ultimate 3000 RSLC-Nano liquid chromatography system. Samples were injected onto a 75 µm i.d., 75-cm long EasySpray column (Thermo) and eluted with a gradient from 0-28 % buffer B over 180 min at a flow rate of 250 nL/min. Buffer A contained 2 % (v/v) ACN and 0.1 % formic acid in water, and buffer B contained 80 % (v/v) ACN, 10 % (v/v) trifluoroethanol, and 0.1 % formic acid in water at a flow rate of 250 nl/min.

Spectra were continuously acquired in a data-dependent manner throughout the gradient, acquiring a full scan in the Orbitrap (at 120,000 resolution with a standard AGC target) followed by MS/MS scans on the most abundant ions in 2.5 s in the ion trap (turbo scan type with an intensity threshold of 5,000, CID collision energy of 35 %, standard AGC target, maximum injection time of 35 ms and isolation width of 0.7 m/z). Charge states from 2-6 were included. Dynamic exclusion was enabled with a repeat count of 1, an exclusion duration of 25 s and an exclusion mass width of ± 10 ppm. Real-time search was used for selection of peaks for SPS-MS3 analysis, with the search performed against the mouse reviewed protein database from UniProt.

Up to 1 missed tryptic cleavage was allowed, with carbamidomethylation (+57.0215) of cysteine and TMT reagent (+229.1629) of lysine and peptide N-termini used as static modifications and oxidation (+15.9949) of methionine used as a variable modification. MS3 data were collected for up to 10 MS2 peaks which matched to fragments from the real-time peptide search identification, in the Orbitrap at a resolution of 50,000, HCD collision energy of 65 % and a scan range of 100–500.

### Mass spec and data analysis

Protein identification and quantification were done using Proteome Discoverer v.3.0 SP1 (Thermo). Raw MS data files were analyzed against the mouse reviewed protein database from UniProt. Both Comet and SequestHT with INFERYS Rescoring were used ^52, 53^. The Reporter Ions Quantifier node within Proteome Discoverer was used for quantitation, using reporter ion intensities. Proteins that were identified by more than 2 peptides with high FDR (1 % cut off) confidence were used for subsequent analysis. For every biological replicate, absolute abundance of each protein was first normalized to the total endogenously biotinylated protein abundance of a particular lysate sample to account for any differences in protein concentrations across samples before comparison. These values were used to calculate the relative enrichment of proteins compared to the respective controls.

### Immunoprecipitation

HEK293 cells overexpressing V5 tagged torsinA and ER-signal sequence were grown in a 10 cm dish to ∼90 % confluency, followed by aspiration of the media and one PBS wash. The cells were collected by centrifugation, the supernatant removed, and the pellet stored at −80 °C. The pellet was lysed in lysis buffer containing 50 mM Tris-HCl pH 8.0, 150 mM NaCl, 1 % NP-40, 1× protease inhibitor, and 1 mM PMSF, followed by vortexing, incubation on ice for 30 min, and sonication. Lysates were then centrifuged at 14,000 × g for 15 min at 4 °C, and the supernatant was collected for protein quantification. A total of 750 μg protein was incubated with ∼50 μL anti-V5 magnetic beads (MilliporeSigma) overnight at 4 °C. The beads were then collected using a Bio-Rad magnetic rack and washed four times with wash buffer (lysis buffer containing 0.5 % detergent). Proteins were eluted using Bio-Rad sample buffer containing 100 mM DTT, and the eluate was loaded onto an SDS-PAGE gel for Western blot analysis.

### Western blot

Lysates were mixed with 4× SDS buffer and run on a NuPAGE 4-12 % Bis–Tris mini gel at 100 V. The gel was then transferred onto Biorad PVDF membrane for 7 min using a Trans-Blot Turbo Transfer System (BioRad). The membrane was blocked with 5 % Blotto (Bio-Rad) in PBS with Tween-20 (PBST) for 1.5 h before primary (anti-CLCC1 1:1000 dilution) antibody was added and incubated on a shaker overnight at 4 °C. The membrane was then washed three times with PBST at 10 min intervals. It was probed with secondary HRP tagged antibody for 1.5 h at room temperature. The membrane was washed three times with PBST and exposed to enhanced chemiluminescence western blot detection kit (Pierce) for 1 min. Blots were imaged with a BioRad Chemidoc MP+.

### Brain tissue fixation and tissue EM

P0 CLCC1-cKO mice were perfused with 2.5% glutaraldehyde in 0.1M sodium cacodylate, followed by brain removal and post-fixation in the same solution overnight at 4 °C. 200 µm coronal sections were obtained using a Leica VT 1200S vibratome. Sections were washed with 0.1 M sodium cacodylate buffer 5 times for 5 minutes per wash and incubated with a mixture of 1 % osmium tetroxide and 0.8 % potassium ferrocyanide in 0.1 M sodium cacodylate buffer for 1 hour in the dark at room temperature. The sections were then washed with water 5 times for 5 minutes and incubated with Uranyless at 4 °C overnight. The following day, excess Uranyless was removed by washing twice with water for 2 minutes at room temperature. Sample dehydration was performed as a graded alcohol series (10 %, 30 %, 2 × 50 %, 2 × 70 %, 2 × 85 %, 2 × 95 %, and 4 × 100 %) for 5 minutes per step at room temperature. For resin embedment, EMbed-812 resin system with DMP-30 was prepared per manufacturer instructions and sections were infiltrated with 1:2 EMbed-812 to ethanol ratio for 30 minutes at room temperature, 2:1 EMbed-812 to ethanol incubation of 45 minutes, 100% EMbed-812 for 1 hour, and 100% EMbed-812 overnight. The following day, fresh EMbed-812 resin was prepared and an additional 2-hour incubation in 100% resin was performed before final embedding and polymerization at 70°C for 48 hours.

Ultrathin sections (60 nm) from brain regions of interest were produced using a Leica EM UC6 ultramicrotome and Diatome Ultra Diamond Wet 35 ° knife. Sections were collected and placed onto formvar/carbon support copper TEM grids. Sections on grids were post-stained with Uranyless for 14 minutes at room temperature and washed with water for 20 seconds. Grids were then stained with Reynold’s lead citrate for 4 minutes at room temperature and washed with water for 20 seconds. Images were collected on a JEOL JEM 1400+ equipped with an AMT BIOSPR16 camera.

### *E. coli* overexpression and co-purification

14xHis-SUMO-torsin1A (aa. 51-332) and all MBP-3C-CLCC1 constructs were cloned into a custom Kanamycin resistant pET-DUET1 plasmid for co-expression. For CLCC1 in isolation, a pET28a plasmid was employed encoding 14x His-MBP-3C-CLCC1. LAP1 and LULL1 expression also used a custom pET28a plasmid encoding either 14xHis-bdNEDD8-LAP1 or LULL1 lumenal domains. For co-expression of torsin1A:CLCC1:LAP1 or LULL1, a modified pET28a plasmid with an ampicillin resistance marker harboring untagged LAP1 or bdNEDD8-LULL1 (to enhance solubility and expression) was employed and co-transformed with the desired torsin1A:CLCC1 pET-DUET1 plasmid and plated in LB-agar with both kanamycin and ampicillin.

Multiple colonies were picked for overnight starters. In all cases, BL21 DE3 LOBSTR cells were used to reduce common Nickel-NTA binding contaminants ^54^. For kanamycin resistant plasmids, *E. coli* were transformed with the plasmid of interest and rescued for 1 hour in SOC media, 100 µL of transformants were used to inoculate 6 mL of LB as starters and grown overnight at 37 °C while shaking at 220 rpm. The next morning, 3 L of LB were inoculated each with 6 mL of saturated overnight cultures and grown at 37 °C while shaking at 180 rpm until absorbance at OD_600_ reached 0.6 – 0.8, then the temperature was decreased to 18 °C for 20 minutes and IPTG was added to a final concentration of 200 µM to induce protein expression.

Cells were harvested after 16 hours by centrifugation at 4000 g for 20 minutes and the cell pellets were resuspended in 10 mL of B1 buffer (50 mM HEPES-KOH pH 8.0, 800 mM NaCl, 5 mM MgCl_2_, 40 mM Imidazole pH 8.0 supplemented with DNase I) per 1000 OD. When purifying LAP1 or LULL1 with torsinA, 1 mM ATP was included in all buffers. Cells were lysed on ice by sonication (Branson, three pulses of 15 s at 20 % intensity with 30 s intervals to prevent sample heating). Lysate was clarified by centrifuging at 18,000 g for 20 minutes. For protein purification, a tandem Nickel-NTA affinity-ion exchange protocol was employed on an AKTA Pure system.

For Nickel-NTA batch purifications, used for surveying CLCC1 mutants, 500 µL of Nickel-NTA Sepharose 6 slurry were added to the clarified lysate and incubated by nutation at 4 °C for 30 min. Beads were pelleted by centrifugation at 1,000 g for 5 min at 4 °C and the supernatant was discarded. The beads were then washed in batch using 40 CV Ni-NTA wash buffer (50 mM HEPES pH=8.0, 300 mM NaCl, 5 mM MgCl_2_, 40mM Imidazole pH = 8.0) and transferred to a gravity column, elution was performed using 2 mL of Ni-NTA elution buffer (50 mM HEPES, pH=8.0; 300 mM NaCl; 5 mM MgCl_2_; 400 mM Imidazole, pH = 8.0). Samples were run on a 4-12 % polyacrylamide SDS-PAGE gel (GenScript) and stained with SimplyBlue Safe Stain (Thermo).

For tandem Nickel-NTA ion exchange chromatography, used for domain mapping, the cleared lysate was applied to a 5 mL Ni-NTA column HisTrapFF; (Cytiva), washed with 5 column volumes (CV) of buffer B1 followed by another 5 CV of buffer A1 (identical to B1 but with 50mM NaCl). Protein was eluted from the Nickel-NTA column with buffer B2 (A1 but with 400mM imidazole) and the Ni elution was directly applied to a 5 mL HiTrapQ anion-exchange column (Cytiva). Protein was then eluted from the Q-column with a 20 CV linear gradient buffer A1 to B1. Peak fractions were pooled (∼30 % B1), avoiding later fractions containing the common contaminants GroEL and DnaK (identified via mass spectrometry), and concentrated to 1 mL using a 30 kDa cutoff filter (Amicon ultra, Millipore) for downstream applications.

For MBP pulldowns, elutions from the Nickel-NTA batch were incubated with 500 µL of Sepharose 6 coupled amylose slurry pre-washed in amylose wash buffer (50 mM HEPES pH=8.0, 300 mM NaCl, 5 mM MgCl2, 1 mM ATP) for 1 hour at 4 °C. Beads were pelleted by centrifugation at 1000 g for 5 minutes and the supernatant was discarded. Beads are resuspended in 20 CV of amylose wash buffer and transferred to a gravity column setup. Elution is performed using 200 µL of amylose wash buffer supplemented with 10 mM maltose.

### Cross-link mass spectrometry

Purified 14xHis-SUMO-torsinA (aa. 51-332) MBP-CLCC1 (aa. 91-164) complexes were purified as described above using a tandem Nickel-NTA/Ion exchange followed by size exclusion chromatography using a Superdex 200 Increase 10/300 GL column (Cytiva), the main peak containing stoichiometric torsinA:CLCC1 was pooled for cross-linking. Cross-linking was performed on complexes at 0.5 mg/mL using disuccinimidyl suberate (DSS) at a concentration of 300 µM for 1 hour at 37 °C. Tris pH 7.4 was added to a final concentration of 100 mM to quench the reaction. 10% SDS in 100 mM triethylammonium bicarbonate (TEAB, Sigma-Aldrich, T7408-100ML) was added to 10 µL of the sample to bring the total volume to 50 µL. Following disulfide bond reduction and alkylation with tris(2-carboxyethyl)phosphine (Sigma-Aldrich, 646547-10x1ML) and iodoacetamide (Sigma-Aldrich, I1149-5G), the sample was digested overnight with 1 µg of trypsin using an S-Trap micro column (Protifi). Peptides were dried in a SpeedVac and reconstituted in 11 µL of 2 % acetonitrile, 0.1 % TFA buffer. 2 µL of sample was injected onto an Orbitrap Fusion Lumos mass spectrometer coupled to an Ultimate 3000 RSLC-Nano liquid chromatography system. 5 separate injections of the sample were performed. Peptides were injected onto a 75 µm i.d., 75-cm long EasySpray column (Thermo) and eluted with a gradient at a flow rate of 250 nL/min from 0 - 5 % buffer B over 1 min, 5 % - 40 % B over 60 minutes, 40 % - 99 % over 25 minutes, and held at 99 % B for 5 minutes before returning to 0 % B for column equilibration. Buffer A contained 2 % (v/v) ACN and 0.1 % formic acid in water, and buffer B contained 80 % (v/v) ACN, 10 % (v/v) trifluoroethanol, and 0.1 % formic acid in water. The mass spectrometer operated in positive ion mode with a source voltage of 2.5 kV and an ion transfer tube temperature of 275 °C. MS scans were acquired at 120,000 resolution in the Orbitrap and up to 10 MS/MS spectra were obtained in the ion trap for each full spectrum acquired using collisionally-induced dissociation (CID) for ions with charges 3-7. Dynamic exclusion was set for 25 seconds after an ion was selected for fragmentation. Peptide identification was performed using Mascot v.3.1 (Matrix Science). Raw MS data files were converted to .mgf format within Proteome Discoverer v. 3.3, and then analyzed using the proteins of interest. Carbamidomethylation (+57.0215) of cysteines was used as a static modification, oxidation (+15.9949) of methionines and DSS monolinks of lysines were used as variable modifications. Crosslinking with DSS (linkage between 2 lysine residues) was also included as a variable modification. Peptide and fragment mass tolerances of 10 ppm and 0.6 Da, respectively, were used, and up to 3 missed cleavages were allowed. Crosslinked peptide identifications were excluded if they did not meet the 5 % FDR threshold.

### Immunostaining

Neurons plated on coverslips were washed with sterile PBS and fixed for 10 min with pre-warmed 4 % paraformaldehyde (PFA) (Electron Microscopy Sciences) in PBS. Fixed neurons were rinsed three times with PBS and permeabilized in 0.1 % Triton-X-100 in PBS for 5 min. Neurons were then incubated in blocking buffer containing 5 % normal donkey serum (Jackson Research) for 1 hour, followed by incubation with primary antibodies diluted in PBS containing 2.5 % normal donkey serum overnight in 4 °C. The following day, neurons were washed three times in PBS, stained with Alexa Fluor tagged secondary antibody for 1.5 h and washed three times with PBS. DNA was stained using Hoechst 33342 for 10 min. Cells were washed twice with PBS and mounted in ProLong gold antifade mountant (Thermo) for confocal. Primary antibodies used for fluorescence imaging in this study are as follows: anti-Ubiquitin (Sigma ST1200, 1:250) and anti-Map2 (Novus Biologicals NB300-213, 1:1,000).

### U2OS transfection

For immunocytochemistry (ICC), wild type U2OS cells were cultured on a gridded MatTek dish in McCoy’s media supplemented with 10 % FBS, 1 % Penstrep, and 1 % Glutamax at 37 °C with 5 % CO_2_. Cells were transiently transfected with a mixture of 50 µL of Optimem, 1 µL of Trans-IT transfection reagent, and 500 ng of DNA and was incubated at room temperature for 20 minutes before adding to the cells.

For correlative light and electron microscopy (CLEM), U2OS were co-transfected with a vector corresponding to a protein of interest and a second vector corresponding to GFP for a total amount of 500 ng of DNA transfected.

### Primary neuron culture

Culture surfaces were coated with 50 µg/mL poly-D-lysine for 2 hours at room temperature, rinsed twice with dH₂O, air-dried followed by Laminin coating (5 µg/mL). Dissected P0 mouse cortical tissue was minced and enzymatically digested in 2 mg/mL sterile papain (STEMCELL Technologies) with DNase I in HBSS (Gibco) for 20 minutes at 37°C with periodic swirling. Following digestion, the media was changed and 2 mL of Gibco Neurobasal medium with SM1 added. The tissue fragments were gently triturated and filtered through a 100 µm cell strainer. The cell-containing supernatant was centrifuged at 150 × *g* for 3 minutes, and the resulting pellet was resuspended in Neurobasal complete medium (NBM+) containing Neurobasal supplemented with SM1, GlutaMAX and Penicillin-Streptomycin. Viable cells were counted via Trypan Blue staining and plated at 15000 cells/cm² in NBM+. Cultures were maintained at 37°C with 5% CO₂, with half-medium changes performed every 3–4 days using fresh NBM+.

### Lentiviral production and transduction in primary neuron

HEK293T cells were plated at a concentration of 1 × 10^6^ cells/well in a 6-well plate. 18 h later, cells were transfected with psPAX2 plasmid (1200 ng), pMD2.G (700 ng), and plasmids with the CLCC1^WT^-GFP or CLCC1^AH2^-GFP constructs (1000 ng) using 7.5 µl of TransIT-Lenti (Mirus Bio). 48 h later, the conditioned medium was harvested and strained through a 0.45 µm syringe top filter to remove dead cells and debris. The collected lentivirus was concentrated 50X using lenti-X concentrator (Clontech) following the manufacturer guidelines. The concentrated lentivirus pellet was resuspended in Neurobasal medium.

For transduction, primary cortical neurons were plated at 20,000 cells/well in a 96-well plate. Cells were maintained in Neurobasal complete medium. At DIV 3-4, lentiviruses expressing the CLCC1^WT^-GFP and CLCC1^AH2^-GFP constructs were directly added to the cells at a 1:5 dilution of the concentrated virus. Half-medium change was performed 3 days post transduction. At DIV 9, the neurons were used for subsequent experiments.

### Confocal microscopy

Transfected U2OS were fixed with 4% PFA for 10 minutes and washed with PBS. Cells were permeabilized for 4 minutes in 0.1% Triton X-100 and washed in PBS. Cells were then blocked in a solution of 5% BSA, 2.5% normal donkey serum, and PBS for 1 hour before incubating in 1:500 dilution of mouse anti-FLAG primary antibody overnight at 4C. Cells were washed 3 times with PBS and incubated in a 1:600 dilution of Alexa555 anti-mouse secondary at room temperature for an hour. Cells were then washed twice with PBS and incubated in 1:4000 Hoechst for 15 minutes at room temperature before a final wash with PBS. 60X fluorescent images were collected on a Nikon CSU-W1 SoRa.

For downstream CLEM applications, co-transfected U2OS were imaged at 60X magnification on the Nikon CSU-W1 SoRa spinning disk confocal to determine sites of interest. Images were stitched to create a high magnification, brightfield montaged map for target identification in downstream electron microscopy applications.

### Transmission Electron Microscopy (TEM)

Co-transfected U2OS cells were fixed with 2.5 % glutaraldehyde in 0.1 M sodium cacodylate buffer at pH 7.2 in the dark for 30 minutes at room temperature. Cells were then washed with 0.1 M sodium cacodylate buffer 5 times for 5 minutes per wash and incubated with a mixture of 1 % osmium tetroxide and 0.8 % potassium ferrocyanide in 0.1 M sodium cacodylate buffer for 1 hour in the dark at room temperature. The fixed samples were washed with water 5 times for 5 minutes and incubated with Uranyless at 4 °C overnight. The following day, excess Uranyless was removed by washing twice with water for 2 minutes at room temperature. Sample dehydration was performed as a graded alcohol series (10 %, 30 %, 2 × 50 %, 2 × 70 %, 2 × 85 %, 2 × 95 %, and 4 × 100 %) for 3 minutes per step at room temperature.

For resin embedment, Embed-812 resin system with DMP-30 is prepared per manufacturer instructions and cells are infiltrated with 1:2 EMbed-812 to ethanol ratio for 30 minutes at room temperature followed by a 2:1 EMbed-812 to ethanol incubation of 45 minutes and four further incubations using 100% resin for 45 minutes each before final embedding and polymerization at 70°C for 48 hours. Ultrathin sections were prepared as described above.

### NE bleb quantification and scoring

GFP positive cells were targeted for TEM imaging, and a representative image of the NE was obtained at 10,000X magnification. Images were independently scored for the presence or absence of NE blebs by two observers blinded to experimental conditions. Structures were classified as NE blebs if they exhibited (1) an INM outpouching with a distinct neck continuous with the INM, (2) an intact ONM overlying the bleb, and (3) preserved double membrane architecture of the adjacent NE. Cells were counted as bleb-positive if both observers independently identified at least one structure meeting these criteria.

## Acknowledgments

We thank M. Henne, W. Prinz, and S. Kim for insightful discussions and critical review of the manuscript; A. Lemoff and the UT Southwestern Proteomics Core for assistance with mass spectrometry data acquisition and analysis; the UT Southwestern Electron Microscopy Core Facility for access to a transmission electron microscope; the UT Southwestern Medical Center Transgenic Technology Core Facility for mouse model generation; S. Batra and the UT Southwestern Quantitative Light Microscopy Core Facility for their help with light microscopy data analysis; and D. Sanders and members of the UT Southwestern Center for Alzheimer’s and Neurodegenerative Diseases, the Departments of Neuroscience and Biophysics, and the Shahmoradian and Dauer laboratories for valuable feedback and experimental discussions. This work was supported by NIH RO1NS110853, RO1NS109227, RO1DK118480 to W.T.D.

## Author Contributions

B. T. H. H., V. E. C., S. S. P., S.K., and W. T. D. conceived the project. S. K. performed the APEX2 screen and downstream assays, all primary neuronal culture and related assays, and HEK293 pull-down experiments. B. T. H. H. and V. E. C. conducted all co-purification, binding assays, mass spectrometry experiments, and mutagenesis studies. T. T. D. carried out sample preparations and downstream EM data collection. V.E.C and B.T.H.H. prepared illustrations and figures with panel contributions from S.K. The paper was written by V. E. C. and W. T. D. and edited by V.E.C, B.T.H.H., S.S.P., S.H.S., and W.T.D. with input from all authors. W. T. D., V. E. C., S. S. P. and S. H. S. supervised the work.

---

**Supplemental Figure 1:**
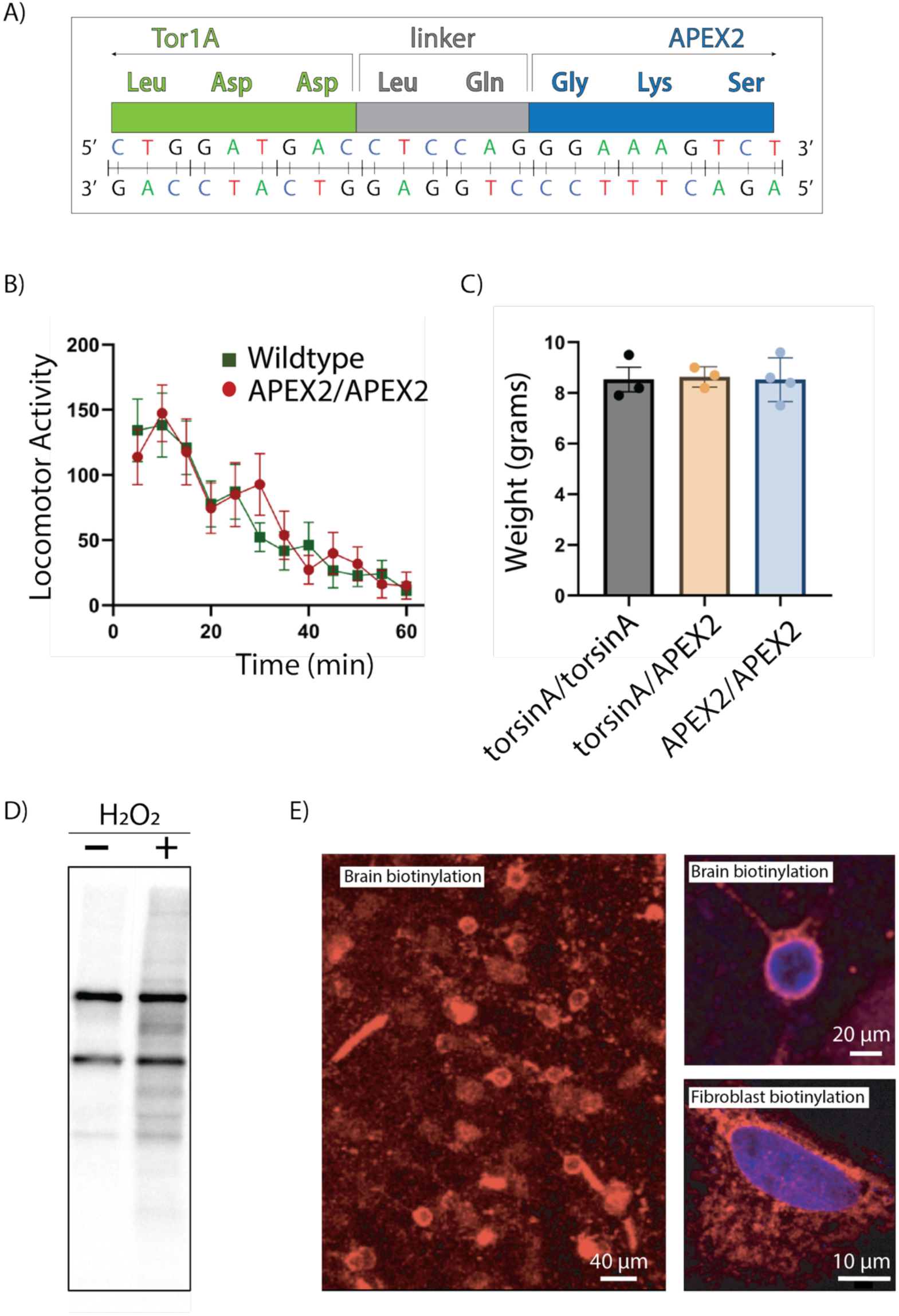
(A) Diagram and sequence of the torsinA-APEX2 fusion junction used in Fig. 1A. **(B)** Locomotor activity of *Tor1a^APEX2/APEX2^* compared to *Tor1a^+/+^* mice. (n=10 *Tor1a^APEX2/APEX2^* and n=11 *Tor1a^+/+^* mice). Data are presented as mean ± SEM. **(C)** Body weight of mice compared between *Tor1a^+/+^*, *Tor1a^+/APEX2^*, *Tor1a^APEX2/APEX2^* (n=3 *Tor1a^+/+^*, n=3 *Tor1a^+/APEX2^*, n=4 *Tor1a^APEX2/APEX2^* mice from a single litter. Data are presented as mean ± SEM). **(D)** Biotin immunoblot from brain tissue lysate with and without the addition of hydrogen peroxide. **(E)** TorsinA-APEX2 biotinylation of mouse tissue stained with NeutrAvidin-DyLight633, showing characteristic NE/ER staining. Left panel from acute brain slice, top right panel shows a single neuron from a brain slice. Bottom right panel shows a single primary fibroblast isolated from a *Tor1a^APEX2/APEX2^* mouse. Left scale bar = 40 µm. Top right scale bar = 20 µm. Bottom right scale bar = 10 µm.

**Supplemental Figure 2:**
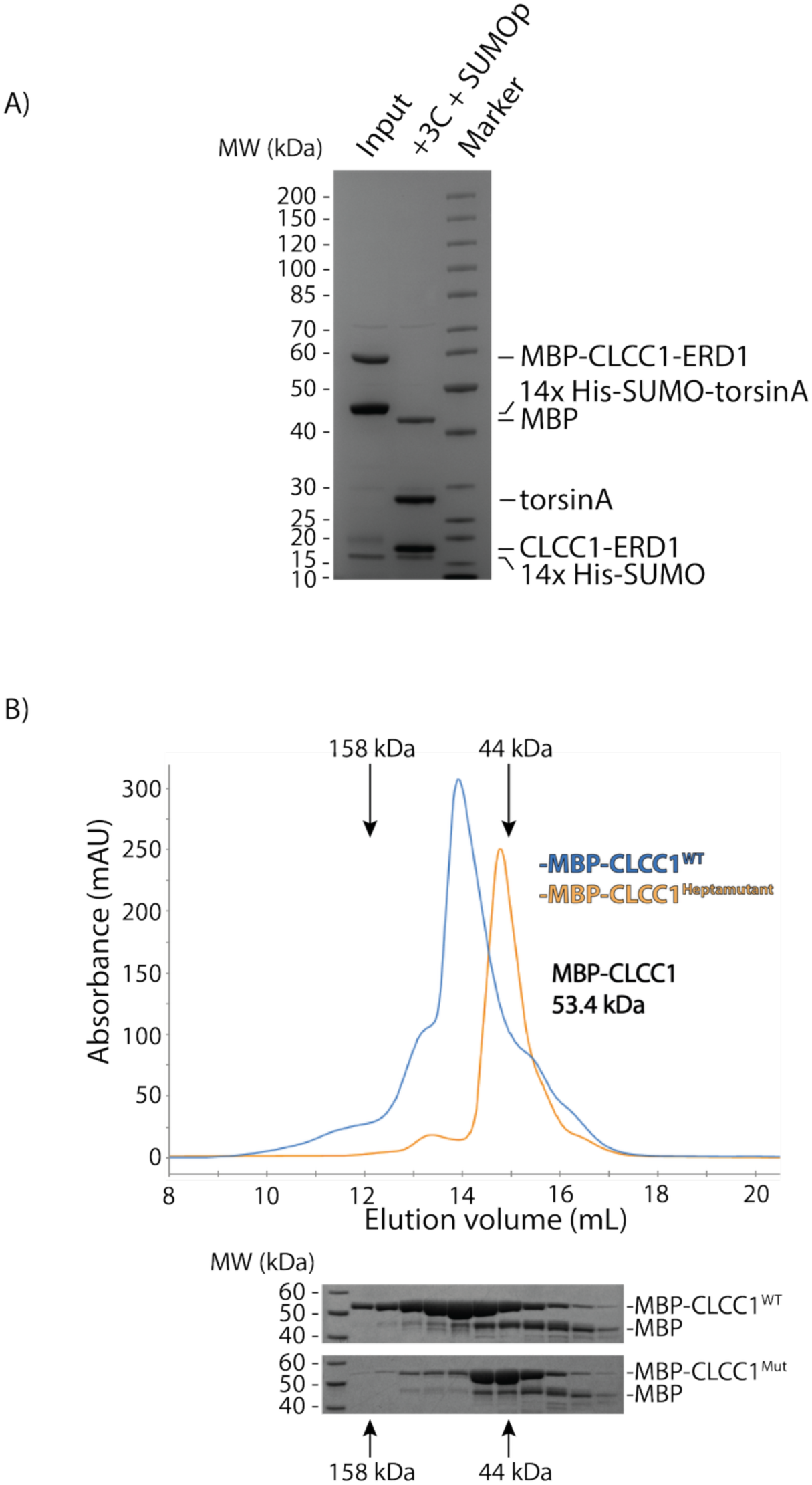
(A) SDS-PAGE of copurified torsinA CLCC1 complexes, and of proteolytic solubility tag cleavage to validate the identity of the proteins of interest. **(B)** Size exclusion chromatography traces of dimeric MBP-CLCC1^WT^ (blue) versus monomeric MBP-CLCC1^heptamutant^ (orange). SDS-PAGE gels corresponding to the main peaks of the size exclusion chromatogram (above). Gels show identical fractions aligned to elution volume with an evident shift between dimeric and monomeric CLCC1.

**Supplemental Figure 3:**
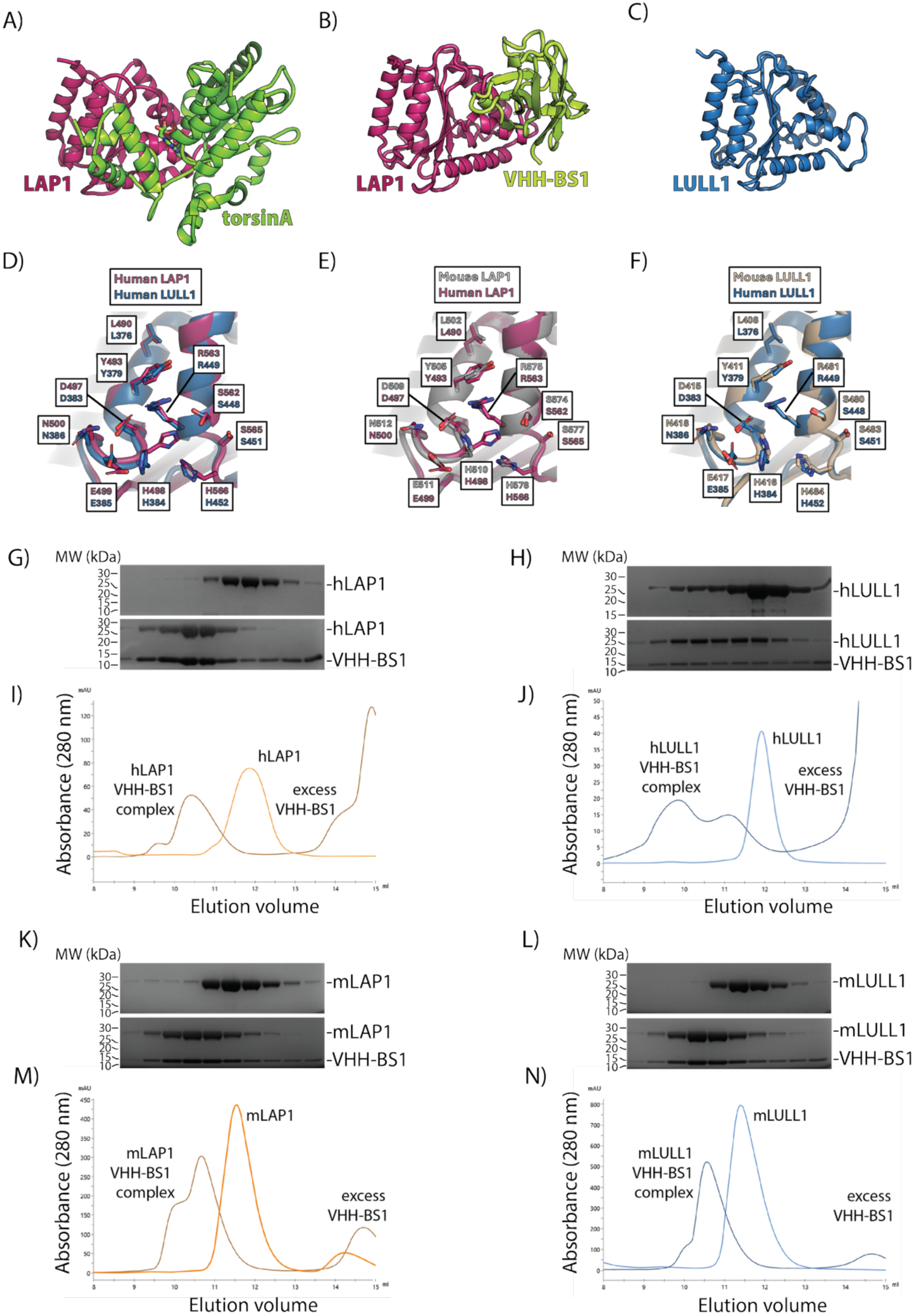
(A-C) Comparison of AlphaFold3 predictions of a LAP1-torsinA complex, the crystal structure of LAP1-VHH-BS1, and a model of LULL1 derived from the co-crystal structure of LULL1-torsinA and VHH BS2 (PDB ID: 5J1S). LAP1 and LULL1 are shown in the same orientation in each panel to highlight that torsinA and VHH-BS1 compete for the same surface of LAP1 or LULL1. **(D-F)** Structural models of superposed human LAP1 and LULL1, mouse LAP1and human LAP1, and mouse LULL1 and human LULL1. Key residues predicted to be engaged by VHH-BS1 are identical and labeled. **(G-N)** SDS-PAGE gel and relevant SEC trace showing stable binding of VHH-BS1 to human LAP1 (G, I), human LULL1 (H, J), mouse LAP1 (K, M), and mouse LULL1 (L, N).

